# Type IV pilus and flagellum-independent surface detection in *Pseudomonas aeruginosa*

**DOI:** 10.64898/2026.12.16.774677

**Authors:** Nathan Roberge, Lori L. Burrows

## Abstract

The opportunistic pathogen *Pseudomonas aeruginosa* deploys type IV pili (T4P) to engage with, spread across, and adapt to surface contact. When pili contact a surface, signals transmitted through the T4P-associated Pil-Chp cluster stimulate intracellular production of the secondary messenger cyclic-adenosine monophosphate (cAMP), which in turn upregulates the expression of virulence and other sessile lifestyle-associated genes. Mutants that lack the first node of this signaling relay, PilJ, are therefore deficient in T4P production, motility, and surface detection highlighting this receptor as among the most important T4P regulatory components. In this work, we show that PilJ signaling is not essential for T4P function or surface adaptation when a Pil-Chp negative feedback modulator, PilH, is disabled. Both twitching motility and cAMP generation in response to surface contact are maintained in the absence of PilJ, but these phenotypes continue to rely on downstream Pil-Chp components. We also show that in the absence of PilJ and PilH, neither T4P nor the flagellum are required for cAMP production, indicating that other sources of stimuli can contribute to *P. aeruginosa* surface detection and adaptation. Taken together, this work highlights that T4P and certain components of the Pil-Chp network are dispensable for *P. aeruginosa* surface recognition.

**Significance:** *Pseudomonas aeruginosa* surface engagement and adaptation are critical steps during infection. Type IV pili (T4P) are the major contributor to surface detection. When T4P contact a surface, a signal(s) is transmitted through the T4P-associated Pil-Chp cluster which leads to the production of cyclic-adenosine monophosphate and a corresponding increase in the production of virulence genes. Bacteria that lack the first signal detection receptor in the relay, PilJ, are severely attenuated in assembling pili and detecting surface contact. In this work, we show that PilJ is dispensable for T4P function and surface adaptation when an additional negative regulator of the Pil-Chp network, PilH, is also impaired. Furthermore, bacteria that lack PilJ and PilH do not need T4P to sense surface contact. This work highlights that T4P and some components of conventional signaling pathways are not needed for surface detection in *P. aeruginosa*.

## Introduction

Diverse bacteria and archaea produce type IV pili (T4P) (1), surface-exposed protein appendages that enable cells to engage with surfaces (2–4), translocate across them (5, 6), take up environmental DNA (7, 8), and form biofilms (9, 10). In the opportunistic pathogen *Pseudomonas aeruginosa*, T4P allow cells to adhere to surfaces which subsequently upregulates surface-associated phenotypes (11, 12). In current models, pili engage a surface and tension is exerted upon the pilus filament (13, 14). This propagates a signal to the T4P-associated methyl-accepting chemotaxis protein (MCP) homologue, PilJ (13, 15). PilJ stimulates the autophosphorylation of an associated histidine kinase, ChpA, which in turn mediates phosphoryl transfer to two distinct response regulators, PilG and PilH (16). Phospho-PilG stimulates the activation of the adenylate cyclase, CyaB, which catalyzes the production of the secondary messenger cyclic-adenosine monophosphate (cAMP) from ATP (17, 18). PilH functions as a negative feedback regulator to dampen PilG signaling (19), but both response regulators also play a role in coordinating the subcellular localization of critical T4P ATPases (20). Increased cAMP production enhances the expression of the Vfr (virulence factor regulator) regulon to promote virulence-associated phenotypes, including twitching motility and protein toxin export by the type II secretion system (T2SS) (11, 17). Together, the Pil-Chp regulatory cluster (**Fig 1A**), which is homologous to the flagellar Che cluster (21, 22), enables *P. aeruginosa* to sense and adapt to surface contact through cAMP generation (23).

**Figure 1:**
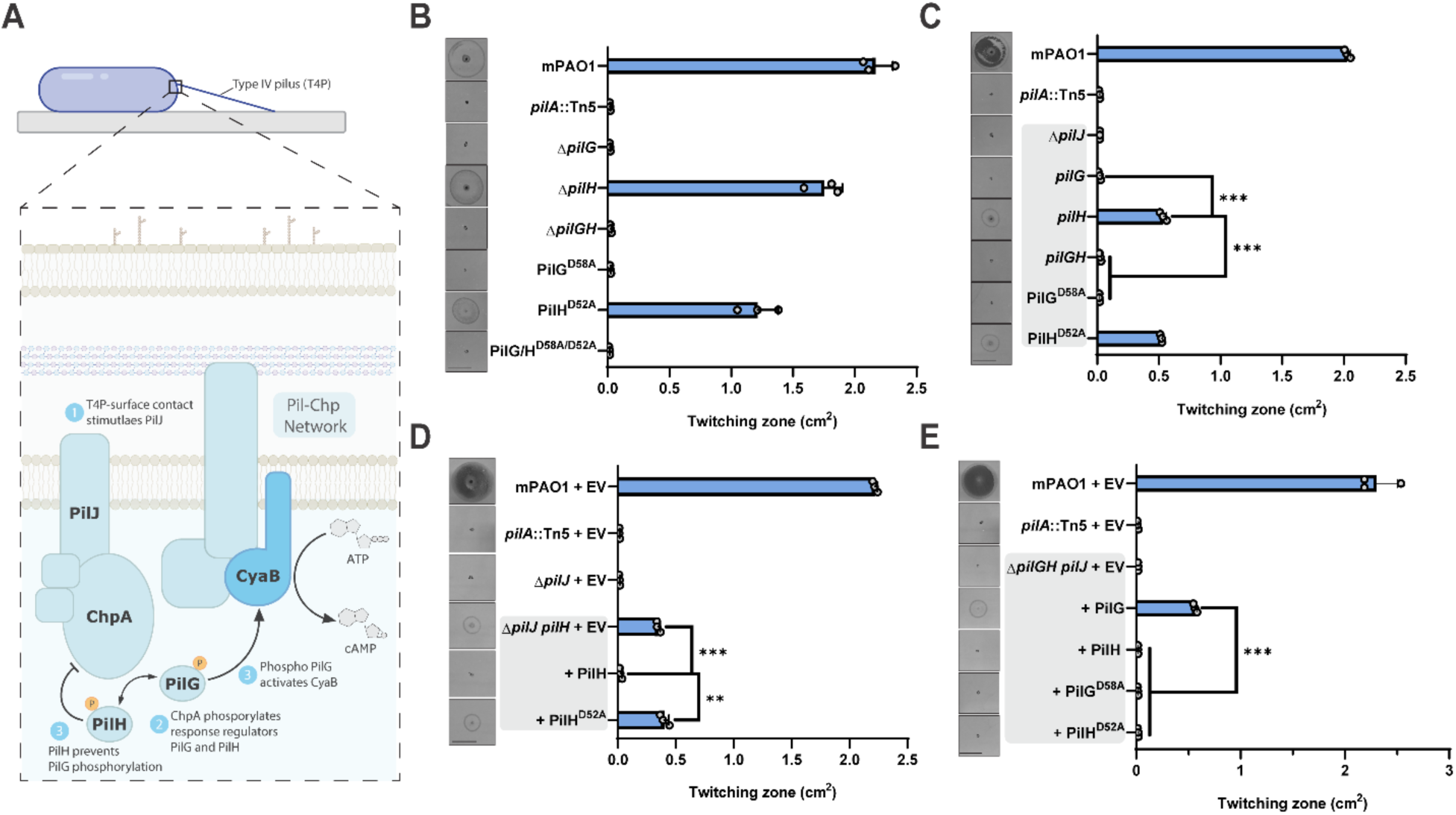
*PilJ* is not required for twitching motility in the absence of *pilH*. **(A)** Model of CyaB activity stimulation by the Pil-Chp network following T4P surface contact in *P. aeruginosa*. T4P surface contact propagates a signal to the MCP homologue, PilJ. This signal stimulates ChpA autophosphorylation and phosphoryl-transfer to the two associated receiver domain proteins PilG and PilH. Phospho-PilG activates CyaB activity while PilH serves a phosphate-sink and negative feedback modulator. **(B)** Quantification of sub-agar stab twitching motility zones of mPAO1 Pil-Chp response regulator mutants. Representative crystal violet-stained twitching zones are shown to the left. Bars represent the means of duplicate samples from three independent experiments ± SD. **(C)** Quantification of sub-agar stab twitching motility zones of an mPAO1 Δ*pilJ* mutant with secondary mutations. Strains grouped in the grey box are in the Δ*pilJ* background. Representative twitching zones are shown to the left. Bars represent the means of duplicate samples from three independent experiments ± SD. **(D)** Quantification of sub-agar stab twitching motility zones of an mPAO1 Δ*pilJ pilH* mutant expressing PilH variants. Strains grouped in the grey box are in the Δ*pilJ pilH* background. Representative twitching zones are shown to the left. Bars represent the means of triplicate samples from three independent experiments ± SD. **(E)** Quantification of sub-agar stab twitching motility zones of an mPAO1 Δ*pilGH pilJ* mutant expressing Pil-Chp response regulator variants. Strains grouped in the grey box are in the Δ*pilG pilH pilJ* background. Representative twitching zones are shown to the left. Bars represent the means of triplicate samples from three independent experiments ± SD. All scale bars = 1 cm. **\*\***: 0.01 ≥ *p* ≥ 0.001; **\*\*\***: *p* < 0.001 (One-way ANOVA with Dunnett’s test for multiple comparisons). All proteins are expressed from pHERD30T vector (**EV**: empty pHERD30T vector) and induced with 0.1% arabinose.

In this model, PilJ function is essential for proper pilus assembly and dynamics. Strains that lack this protein produce significantly fewer and shorter pili (24), with pilus length being an important determinant for T4P function (11, 25). Similarly, PilJ-dependent signaling is also an essential component of *P*. *aeruginosa* surface detection, cAMP production (23, 26), twitching motility (11), and robust virulence factor responses (17). In this study, however, we show that PilJ is not essential for *P. aeruginosa* cAMP generation or population-level twitching motility.

When the negative feedback regulator PilH is deleted or inactivated, bacteria can both twitch and upregulate intracellular cAMP levels following surface engagement in the absence of PilJ. PilJ-independent surface detection persists when both T4P and flagellar filaments are deleted, indicating that *P. aeruginosa* does not require input from either appendage for CyaB activation. Rather, PilG activation by ChpA is the minimum determinant for *P. aeruginosa* surface-sensing in the absence of PilJ, suggesting that ChpA activity can be stimulated by additional cellular inputs when the normal regulatory brake in the form of PilH is removed.

## Results

### PilJ is not required for twitching motility at the population level

The PilG and PilH response regulators of the Pil-Chp system are required for normal twitching motility (19, 20, 27). When *pilG* is deleted or inactivated through mutation of its phospho-acceptor residue to alanine (PilG^D58A^) (19), levels of *P. aeruginosa* (mPAO1) twitching motility are consistent with those of a non-motile *pilA* mutant (*pilA*::Tn5) (26) (**Fig 1B**). In contrast, when *pilH* is deleted or inactivated in the same way (PilH^D52A^) (19), bacteria retain twitching motility though it is attenuated with respect to the wild type (**Fig 1B**). Similarly, *pilJ* mutants are also non-motile under these conditions, but interestingly, twitching motility can be rescued in that background when *pilH* is also deleted or its phospho-accepting D52 is substituted to alanine (19) (**Fig 1C**). A Δ*pilH pilJ* double mutant twitches significantly more than the corresponding Δ*pilJ pilG* or PilG^D58A^ mutants (**Fig 1C**). Consistent with this, expression of *pilH* but not PilH^D52A^ from a multi-copy plasmid suppresses twitching motility in a motile Δ*pilH pilJ* double mutant, indicating that a functional *pilH* allele is sufficient to inhibit twitching in the absence of *pilJ.* Likewise, only complementation with wild type *pilG* is sufficient to restore twitching motility in a Δ*pilH pilG pilJ* background (**Fig 1D**) suggesting that phosphorylatable PilG is still required to support twitching motility when essential Pil-Chp components, like PilJ, are lost. Expressing PilG^D58A^ in wild type mPAO1 also suppresses twitching motility (**Fig S1**).

This dominant-negative phenotype indicates that this variant is expressed under these conditions and supports the idea that only phosphorylatable PilG can sustain twitching motility.

### PilJ and surface protein appendages are dispensable for *P. aeruginosa* surface-sensing

Given that PilJ is not required for *P. aeruginosa* population-level twitching motility under certain conditions, we next wondered whether strains lacking this receptor could still sense surface contact. T4P and the Pil-Chp system are major inputs required for cAMP generation following surface engagement (21, 28), with the flagellum providing some support for secondary messenger production upon initial contact (12). Consistent with this, intracellular cAMP levels increase in the wild type strain following surface engagement relative to cells grown in liquid (**Fig 2A**) (14). This surface-dependent cAMP increase is lost upon disruption of *pilA,* encoding the T4P major pilin subunit, highlighting the essential contribution of T4P to cAMP generation under these conditions. As expected, deletion of CyaB or expression of a constitutively active variant (CyaB^R456L^) (29) reduces or increases intracellular cAMP levels, respectively (**Fig 2A**). In our assay conditions, a Δ*pilJ* mutant fails to produce cAMP following surface contact (**Fig 2A**), consistent with a defect in pilus assembly or function as reported previously (21, 30). However, introducing a secondary Δ*pilH* or PilH^D52A^ mutation into the Δ*pilJ* background restores surface contact-dependent cAMP generation. In contrast, secondary *pilG* loss-of-function mutations failed to restore cAMP production (**Fig 2A**), consistent with both of these mutants being non-motile (**Fig 1E**). We further observed increased levels of intracellular PilO, one of a set of pilus structural components whose expression is increased in response to elevated cAMP production (11, 17), in the Δ*pilJ pilH* double mutant, but not the Δ*pilJ* or Δ*pilJ pilG* mutants (**Fig 2B**).

**Figure 2:**
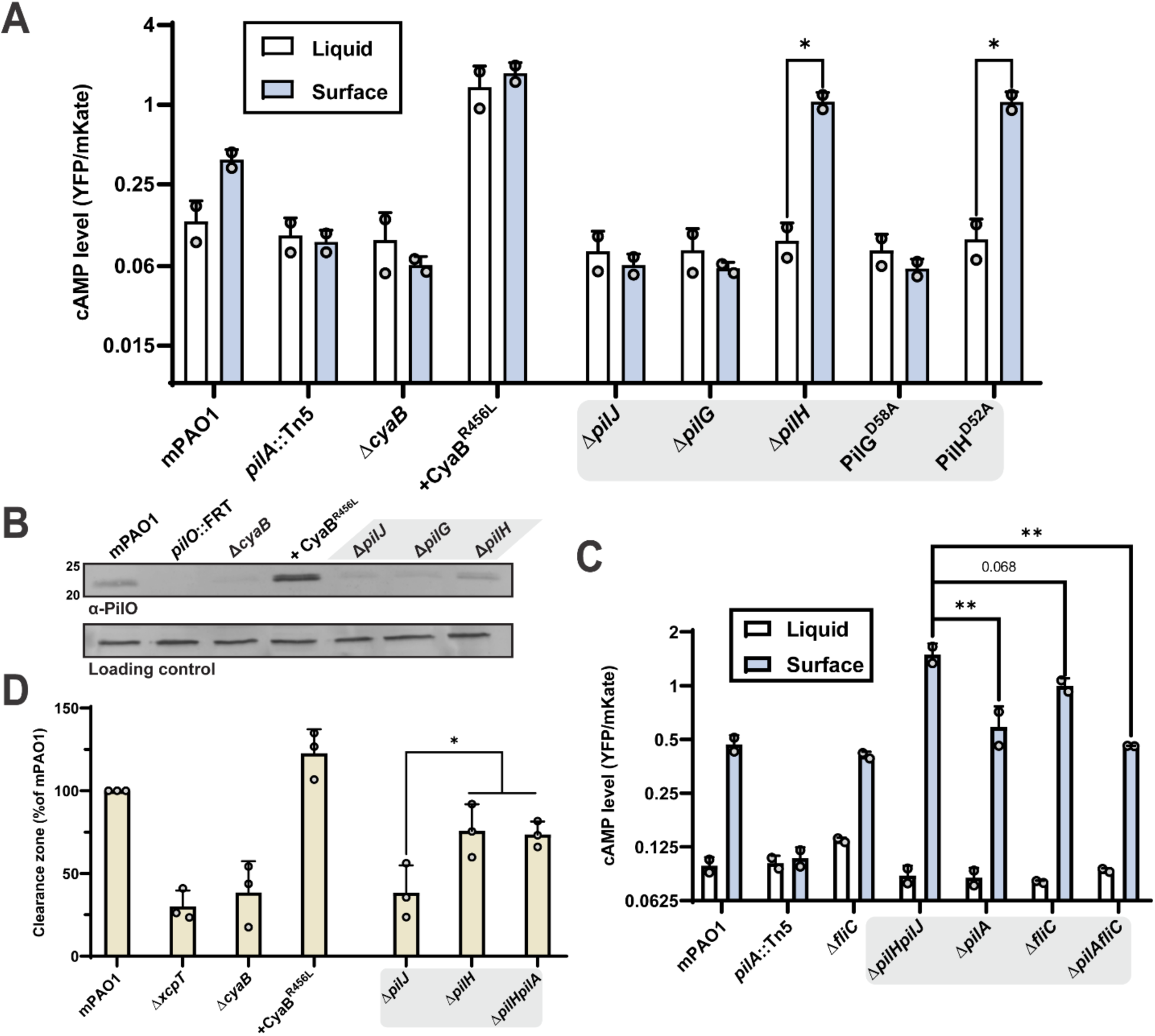
*P. aeruginosa* Δ*pilJ pilH* mutants can sense surface contact without T4P or flagellar filament input. **(A)** Plasmid-based cAMP reporter assay quantifying cAMP-dependent YFP expression (*PaQa*) normalized to constitutive mKate expression (*rpoD*). Strains grouped in the grey box are all in a Δ*pilJ* background. Bars represent the means of duplicate samples from two independent experiments ± SD. **\***: 0.05 ≥ *p* ≥ 0.01; (Two-tailed Welch’s *t-*test). **(B)** Representative PilO Western blot. Sample loading was normalized to a non-specific band shown below. Strains grouped in the grey box are all in a Δ*pilJ* background. Molecular weight is indicated to the left. Blot is representative of three independent experiments. **(C)** cAMP reporter assay of the specified mutants. Strains grouped in the grey box are all in a Δ*pilH pilJ* background. Bars represent the means of duplicate samples from two independent experiments ± SD. **(D)** Quantification of the indicated strain colony area subtracted from the skim milk clearance area. A Δ*xcpT* T2SS endo-pilin mutant is used as a negative control. Strains grouped in the grey box are all in a Δ*pilJ* background. Bars represent the means of duplicate samples from three independent experiments ± SD.**\***: 0.05 ≥ *p* ≥ 0.01; **\*\***: 0.01 ≥ *p* ≥ 0.001; (One-way ANOVA with Dunnett’s test for multiple comparisons). **+CyaB^R456L^**: CyaB R456L in pBADGr vector expressed in mPAO1.

Intracellular levels of the pilus component PilT were comparatively unchanged (**Fig S2**), consistent with minimal cAMP-dependent transcriptional variation observed for that gene (17). Taken together, PilJ is not required for surface contact-dependent cAMP generation when PilH is mutated.

Inputs from T4P or the flagellum contribute independently to changes in intracellular secondary messenger levels in *P. aeruginosa* (12, 28, 31). We therefore wondered whether either protein appendage was still the principal cAMP signal input when *pilJ* was absent. To assess this, we quantified intracellular cAMP levels in the Δ*pilJ pilH* double mutant which also lacked the major pilin or flagellin subunits (*pilA* or *fliC*, respectively). Interestingly, loss of *pilA, fliC*, or both components did not abolish surface-dependent cAMP production (**Fig 2C**). Each mutant lacking *pilA* was non-motile and resistant to infection by the T4P-specific phage DMS3 (6, 32), while the *fliC* mutant failed to swim through semi-solid media (**Fig S3**). Loss of *pilA* significantly reduced cAMP generation relative to the Δ*pilJ pilH* parent (**Fig 2C**), highlighting some signaling input from T4P. A Δ*pilJ pilH pilA* triple mutant also had significantly increased T2SS activity compared to the Δ*pilJ* mutant alone (**Fig 2D**), suggesting that this cAMP-dependent phenotype (11) is also upregulated despite these cells lacking conventional input.

### ChpA is necessary for PilJ-independent pilus function

Having established that neither PilJ nor T4P are essential for *P. aeruginosa* surface responses, we wondered how PilG is activated in these strains. We reasoned that the Pil-Chp histidine kinase, ChpA, could still be responsible for PilG activation in absence of PilJ. ChpA mutants are non-motile, and a secondary PilG or PilH mutation in this background failed to restore motility, unlike the Δ*pilJ* equivalents (**Fig 3A**). Similarly, neither a Δ*chpA* nor Δ*chpA pilH* double mutant responded to surface contact, unlike the Δ*pilJ pilH* double mutant (**Fig 3B**), together indicating that ChpA function is required for PilG activation.

**Figure 3:**
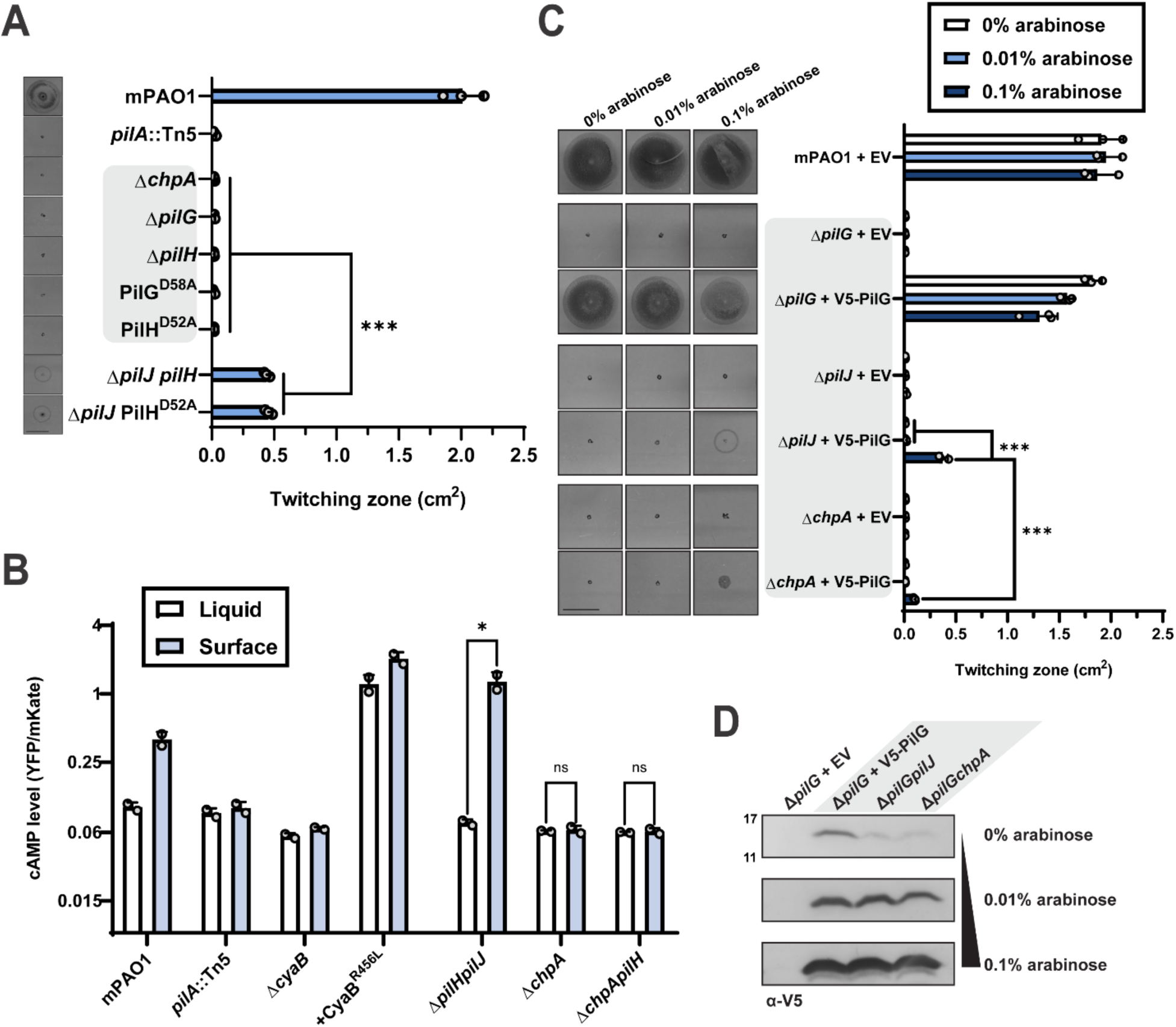
Loss of *pilH* does not restore pilus function in a Δ*chpA* background. **(A)** Quantification of sub-agar stab twitching motility zones of an mPAO1 Δ*chpA* mutant with secondary mutations. Representative crystal violet-stained twitching zones are shown to the left. Strains grouped in the grey box are in the Δ*chpA* background. Bars represent the means of duplicate samples from three independent experiments ± SD. **\*\*\***: *p* < 0.001; (One-way ANOVA with Dunnett’s test for multiple comparisons). **(B)** Plasmid-based cAMP reporter assay quantifying cAMP-dependent YFP expression (*PaQa*) normalized to constitutive mKate expression (*rpoD*). Bars represent the means of duplicate samples from two independent experiments ± SD. **ns**: *p* > 0.05; **\***: 0.05 ≥ *p* ≥ 0.01; (Two-tailed Welch’s *t-*test). **(C)** Quantification of sub-agar stab twitching motility zones of an mPAO1 Δ*chpA* mutant with secondary mutations. Representative twitching zones are shown to the left. Bars represent the means of duplicate samples from three independent experiments ± SD. Strains grouped in the grey box are in the Δ*pilG* background. **(D)** Representative V5-tagged PilG Western blot. Sample loading was normalized total intracellular protein content. Strains grouped in the grey box are expressing the same N-terminally V5-tagged PilG variant. Molecular weight is indicated to the left. Blot is representative of three independent experiments. All scale bars = 1 cm. **EV**: empty pHERD30T vector, **V5-PilG**: N-terminally V5-tagged PilG in pHERD30T vector.

Since a Δ*pilH* mutation can rescue motility and surface detection in a Δ*pilJ* but not a Δ*chpA* background, we next sought to determine why PilH loss-of-function alters pilus function when only certain Pil-Chp components are missing. To address this, we overexpressed N-terminally V5 epitope-tagged PilG from a multi-copy plasmid in a Δ*pilG pilJ* or Δ*pilG chpA* background and quantified twitching motility. At the highest concentration of inducer (0.1% arabinose), V5-PilG overexpression significantly increased twitching motility compared to the lower induction conditions or empty vector controls (**Fig 3C, 3D**). Similarly, V5-PilG overexpression supported twitching motility at the highest inducer concentration in the Δ*chpA* background. The Δ*pilG chpA* strain complemented with V5-PilG twitched significantly less than the Δ*pilG pilJ* complemented strain (**Fig 3C, 3D**), however, further indicating that ChpA is a greater contributor to T4P function than PilJ. Limited PilG activation in the Δ*chpA* mutant is likely attributable to non-specific phosphorylation by small intracellular chemical phospho-donors (33). Inducing expression of the PilG^D58A^ variant did not complement motility in the same backgrounds (**Fig S4**), further supporting the idea that twitching in the absence of certain Pil-Chp components is reliant on phosphorylatable PilG.

Taken together, these data suggest that increasing the abundance of phosphorylatable PilG is sufficient to support twitching motility even in the presence of chromosomally expressed PilH.

## Discussion

Despite their established roles in coordinating surface-adaptation responses in *P. aeruginosa* (24, 28), certain components of the Pil-Chp system are not required to respond to these stimuli (**Fig 1, 2**). Rather, the CyaB-activating response regulator, PilG, and its cognate histidine kinase, ChpA, can bypass PilJ-dependent activation when PilH is removed. PilH is a negative feedback inhibitor that functions to prevent sustained PilG activation by ChpA (19). In the rod-shaped bacterium *P. aeruginosa*, T4P are typically assembled at the cell poles. Twitching motility, for example, is directional and requires coordination of T4P production at the poles so that bacteria can travel in a single direction (19, 20). In individually twitching cells, intracellular levels of PilG are more abundant at the leading pole to promote pilus assembly through the asymmetric recruitment of the critical T4P assembly ATPase, PilB (19). PilH acts as a brake in this model to prevent runaway PilG activation and thus enable reversible pole switching when cells need to change direction. Δ*pilH* mutants are unable to reverse following a collision with other cells owing to biased asymmetric polar T4P assembly (19). Subcellular PilG distribution is therefore tightly controlled, likely to facilitate proper T4P assembly responses to environmental cues. In keeping with this idea, fluorescently-tagged PilG is sequestered at the cell poles, whereas fluorescent PilH fusions are diffusely distributed throughout the cell (19). These disparate localization patterns seem to reflect a mechanism to keep PilG activation contained to cellular compartments where PilJ and ChpA signaling can result in productive T4P assembly.

In this work, we show that when PilH is non-functional, PilJ is no longer essential for population-level twitching motility (**Fig 1C, 1E**) or surface adaptation (**Fig 2**). Conversely, ChpA is still required for these phenotypes (**Fig 3A**) suggesting that ChpA autophosphorylation is stimulated through some alternative mechanism. This source notably does not require T4P or flagellar filament input (**Fig 2C, 2D**). The question therefore remains as to what alternative signal(s) activates ChpA? Experimental evidence supports that CheA homologues such as ChpA (16, 21) can autophosphorylate and have basal kinase activity *in vitro* (34). The Δ*pilJ pilH* or PilH^D52A^ mutants, however, show surface contact-dependent cAMP production that is distinctly absent in liquid cultures (**Fig 2A**). This result suggests that some form of signal is transmitted to ChpA only upon surface contact. We speculate that the signal could be propagated through an alternative MCP or separate signaling module produced by *P. aeruginosa*. This organism encodes 26 predicted MCP homologues (21) comprising four distinct motility clusters (35), including PilJ and the Pil-Chp network. These receptors generally sense chemical ligands to direct flagellar motility in response to chemotactic signals (21, 36, 37). There is limited evidence that PilJ senses ligands directly (21), the primary stimulus is instead thought to be tension exerted upon the pilus filament (13, 38) and/or interactions with pilus retraction ATPases (23) following surface-engagement. If ChpA could be stimulated by other MCPs which detect distinct signals, this could rationalize why neither T4P nor the flagellum are essential for surface detection (**Fig 2C**). There is evidence that other Pil-Chp components, such as the ChpA-PilJ adapter protein, ChpC (39), can specifically promote directional twitching motility in response to various external substrates like BSA or mucin (40). Perhaps ChpC may promote or regulate ChpA contacts with alternative receptors that sense different signals, though more thorough biochemical support for this hypothesis is still needed. In this scenario, PilH may function as a brake for PilG activation at the cell poles where T4P function predominates, while simultaneously preventing, or functionally limiting, aberrant PilG phosphorylation events at the poles and/or outside of these compartments (**Fig 4**). Certain *P. aeruginosa* MCP receptors, such as WspA for example, can localize along the cell periphery (41), though most *P. aeruginosa* MCPs described are found near the poles (42–44). If ChpA could potentially engage with receptors besides PilJ, it might explain why PilH demonstrates diffuse subcellar localization, to disrupt non-specific PilG activation throughout the cell. Increasing PilG protein levels promotes T4P function in a Δ*pilJ* background (**Fig 3C, D**) suggesting that the amount of activated phospho-PilG under native expression conditions is partially maintained by the relative PilG/H ratio.

**Figure 4:**
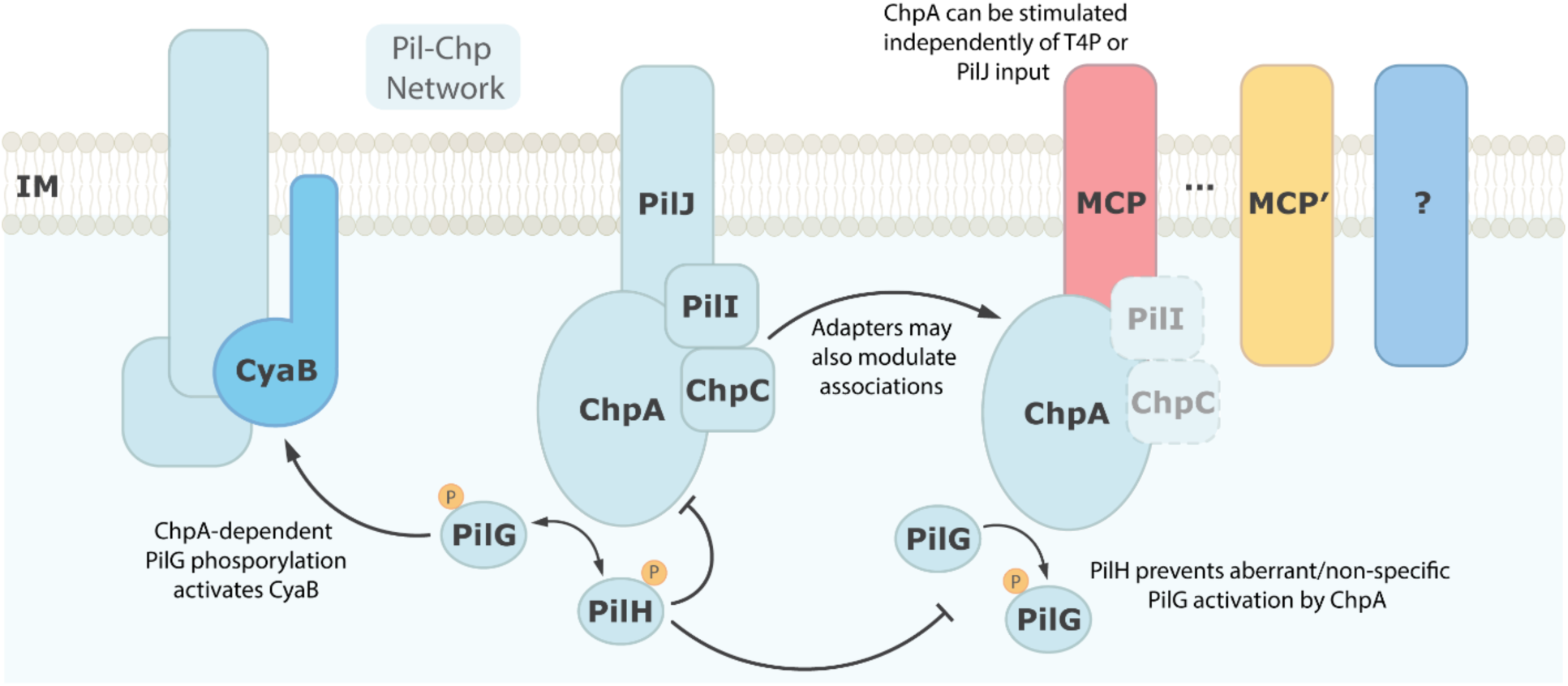
Model for aberrant PilG activation by ChpA. When PilH is present to compete for with PilG for ChpA binding, both response regulators are phosphorylated. PilG functions to promote T4P assembly and CyaB activation while PilH dampens this positive feedback loop. When PilJ and PilH are removed, ChpA activity is stimulated through alternate sources, potentially through MCP or alternative signalling protein engagement. The PilJ-ChpA adapter proteins PilI and/or ChpC may also modulate these alternate receptor association(s). These signals stimulate PilG phosphorylation by ChpA to promote twitching motility, cAMP generation, etc. ChpA activation can occur independently of both T4P and flagellar input signals. PilH prevents or functionally limits these alternative stimulatory signals likely through competition with PilG for ChpA-dependent activation.

Taken together, this work highlights that T4P as well as certain components of the Pil-Chp system are not required for *P. aeruginosa* surface detection. Rather, components such as PilJ and PilH may instead synergistically direct T4P surface-contact inputs towards cAMP synthesis to limit aberrant PilG activation through other sources. These findings broaden our understanding of the ways in which bacteria can adapt to physical cues in their environments.

## Materials and Methods

### Bacterial strains and growth conditions

All strains and plasmids used in this study are outlined in **Table S1**. Bacterial strains were grown aerobically at 37 °C in Lennox lysogeny broth (LB) media (10 g/L tryptone, 5 g/L yeast extract, and 5 g/L NaCl), supplemented with the appropriate concentration of antibiotics where necessary unless otherwise specified. Antibiotics were used at the following concentrations: 15 µg/mL or 30 µg/mL of gentamicin for *E. coli* or *P. aeruginosa* respectively unless otherwise indicated. 200 µg/mL of carbenicillin. Plasmid constructs were generated using *E. coli* DH5α before introduction into the appropriate cellular background by electroporation.

### Plasmid and strain construction

Fragments of interest were PCR amplified from isolated genomic DNA. All PCR primers are listed in **Table S2**. For point mutations, two separate PCR amplified DNA fragments were stitched together through a second single overlap extension PCR, with each DNA overhang including the mutation of interest introduced during primer synthesis. For plasmid construction, the in-frame genetic insert and corresponding vector were digested with the appropriate FastDigest restriction enzymes (ThermoFisher Scientific) as per manufacturer instruction and ligated with T4 DNA ligase. Ligated products were transformed via heat shock into *E. coli* DH5α and selected on 1.5% agar LB media plates supplemented with the appropriate antibiotic.

Following selection, single colonies were harvested, and the plasmid was extracted using a GeneJet plasmid prep kit (ThermoFisher Scientific) for sequence confirmation (Plasmidsaurus or Flow Genomics).

Genetic manipulation of mPAO1 chromosomal DNA was performed by double homologous recombination as previously described (11). In brief, for genetic deletions, ∼500 bp upstream and downstream of the desired target sequence were PCR amplified and purified from isolated PAO1 genomic DNA. Upstream and downstream sequences were engineered to contain∼50-100 bases of the 5ʹ or 3ʹ ends of the gene deletion target to ensure minimal disruption of adjacent genes. Upstream and downstream fragments were digested with the appropriate restriction enzymes along with the suicide vector backbone pEX18Gm. Digested fragments were ligated using T4 ligase and transformed via heat shock into *E. coli* DH5α and selected for on 1.5% agar LB media plates supplemented with gentamicin. Purified and sequenced plasmids were then transformed into *E. coli* SM10 (λ*pir*). A single colony of SM10 harbouring the plasmid was grown overnight in 3 mL of LB media supplemented with gentamicin. The following day, the SM10 culture was mixed with the appropriate strain of mPAO1 overnight culture in a 1:1 ratio (by volume) and pelleted by centrifugation. The resulting cell pellet was resuspended in 50 µL of LB and then spotted on 1.5% agar LB plates pre-dried in a biological safety cabinet for 20-30 min. The spot was allowed to dry at room temperature before being incubated at 37 °C overnight. The following day, the cell spot was scraped into fresh LB media and plated onto premixed *Pseudomonas* isolation agar (Difco) supplemented with 100 µg/mL of gentamicin. The plates were incubated again at 37 °C overnight. Single colonies were then re-streaked again on *Pseudomonas* isolation agar plates supplemented with 100 µg/mL of gentamicin and incubated overnight at 37 °C. The next day, cells were streaked in a zig-zag pattern on 10% LB (1 g/L tryptone, 0.5 g/L yeast extract) with no added NaCl, 1.5% agar, and 5% sucrose media plates and incubated overnight at 37 °C. Single colonies from the sucrose media selection plate were patched again onto a fresh sucrose media plate as well as an LB media plate supplemented with gentamicin. Patches which grew on sucrose media but not on LB with gentamicin were assessed for chromosomal deletion via colony PCR.

For chromosomal knock-in of a point mutation, the same protocol as outlined above was performed only differing at initial construct design. Knock-in constructs were instead generated ∼500 bp upstream or downstream of the mutation site through single overlap extension PCR. Overlap extension primers were also designed to silently introduce or remove a restriction cut site in the genome where applicable to facilitate downstream quality assurance. The remaining procedure was then carried out as described.

### Twitching motility assays

Bacterial strains were streaked onto 1.5% agar LB media plates supplemented with gentamicin where applicable and grown overnight at 37 °C. The following day, cells were picked using a sterile pipette tip and stabbed down to the bottom layer plastic of 1% agar LB media tissue culture treated plates, supplemented with gentamicin, 0.1% dextrose, and arabinose where indicated, pre-dried for 30 min in a biological safety cabinet. Plates were incubated overnight at 37 °C. The following day, the agar was carefully removed with a pipette tip and discarded. The twitching zones adhered to the plate were stained with 0.1% crystal violet dye for a minimum of 10 min, washed twice with DI water, and left to air dry overnight at room temperature. Twitching zone areas were then imaged with a scanner, digitally traced using ImageJ, and either duplicates or triplicates were averaged.

### cAMP reporter assay

The cAMP reporter assay was conducted as previously described (11, 45) with some alterations. Briefly, cells transformed with the reporter construct (*rpoD*:mKate/*PaQa*:YFP) were grown in LB media liquid cultures supplemented with carbenicillin (as well as gentamicin for the high cAMP control carrying CyaB^R456L^-pBADGr) overnight at 37 °C. Overnights were sub-cultured 1:50 in 5 mL of 1X M8 minimal media containing 0.2% glucose, 0.5% casamino acids, and 1 mM MgSO_4_ supplemented with carbenicillin to an OD_600_ of 0.2-0.4. At this point, 200 µL of liquid culture was spread onto 1% agar M8 media plates dried for 30 min in a biological safety cabinet. Liquid cultures and plates were then incubated for an additional 5 hours at 37 °C. After the incubation, 1 mL of sterile 1X PBS was added to each plate, and cells were scraped up with a sterile inoculation loop. 100 µL of cell suspension was taken from each plate and normalized to an OD_600_ of ∼0.2 in sterile 1X PBS. The liquid cultures were also normalized to an OD_600_ of ∼0.2 in sterile 1X PBS. 200 µL of normalized cell suspensions were then added to a black flat clear bottom 96 well plate (Corning). mKate (Ex: 588/Em: 635) and YFP (Ex: 500/Em: 541) fluorescence were measured, and the signal was normalized by dividing YFP/mKate for both surface-adapted and liquid samples.

### Western blot analysis

Whole cell lysates harvested from bacteria grown overnight on LB media plates, supplemented with gentamicin or arabinose where applicable, were first separated on a 15% SDS-polyacrylamide gels. Samples were transferred to a nitrocellulose membrane at 225 mA for 1 hour. The membranes were blocked with 5% (w/v) skim milk (Bioshop) dissolved in 1X Tris-buffered saline (TBS: 20 mM Tris-HCl pH 7.6, 150 mM NaCl) for 2 hours. Primary incubation was performed as previously described using rabbit antisera (46). The membranes were washed 4 times for 5 min with 1X TBS before incubation for 1 hour using alkaline phosphatase-conjugated goat-anti rabbit IgG secondary antibody (BioRad) in a 1:3500 dilution. The membranes were washed 4 times with 1X TBS and developed using alkaline phosphatase developing reagent according to manufacturer’s protocol, before imaging the membranes in an Azure Biosystems 400 transilluminator.

### Skim milk T2SS secretion assay

Liquid cultures were grown overnight in LB media at 37 °C. The next morning, 5 µL of overnight culture was sub-cultured into 3 mL of fresh LB media and grown at 37 °C to mid-logarithmic phase (OD_600_ ∼0.5-1.0). Each culture was normalized to an OD_600_ of 0.1 and 5 μL was spotted onto tryptic soy agar plates supplemented with 1.5% skim milk powder (Bioshop) pre-dried for 30 min in a biological safety cabinet. The spots were allowed to dry at room temperature before incubation overnight at 37 °C. The resulting zones of clearance were then imaged with a scanner, and the zone areas were quantified digitally using ImageJ.

### Phage-susceptibility assays

Bacterial strains were inoculated into 3 mL of LB media liquid cultures supplemented with gentamicin and grown overnight at 37 °C. The next morning, 5 µL of overnight culture was sub-cultured into 3 mL of fresh LB media and grown at 37 °C with shaking to mid-logarithmic phase (OD_600_ ∼0.5-1.0). 20 µL of OD_600_ normalized bacterial suspension was mixed with 6 mL of 1% agar LB media and poured into a 60 mm round plate. The plate was dried in a biological safety cabinet for 30 min before spotting 10 µL of 10^8^ PFU/mL of DMS3 stock on top. The plate was incubated overnight at room temperature. The following day, the plates were incubated again at 37 °C for 2-3 hours before imaging with a scanner.

### Swimming motility assays

Bacterial strains were inoculated into 3 mL LB media cultures and grown overnight at 37 °C with shaking. The next morning, 5 μL of each overnight culture was sub-cultured into 3 mL of fresh LB media and grown at 37 °C with shaking until mid logarithmic phase (OD_600_ ∼0.4-1.0).

The cells were OD_600_ normalized to 0.1. Using a sterile pipette tip, the cells were inoculated halfway into 0.3% agar 1X M8 minimal media plates supplemented 0.2% glucose, 0.5% casamino acids, and 1 mM MgSO_4_ as previously described (47). The plates were poured fresh daily and dried for 30 mins in a biological safety cabinet prior to use. The plates were incubated face-up at 37 °C in a standing incubator overnight. Swimming zone areas were then imaged with a scanner, digitally traced using ImageJ, and either duplicates or triplicates were averaged.

## Acknowledgements

We thank Hanjeong Harvey for help with generating many of the strains in this work. We also thank the McMaster Centre for Microbial Chemical Biology (CMCB) core facility for providing some of the equipment used in this study. This work was supported by a Canadian Institutes of Health Research Project grant (PJT-156080) to LLB. LLB held a Tier 1 Canada

Research Chair in Microbe-Surface Interactions (CRC 2021–00103). NR held an NSERC CGS-D award.

