## Supplementary Figures and Tables for "Type IV pilus and flagellum-independent surface detection in *Pseudomonas aeruginosa*"

lori.burrows@mcmaster.ca


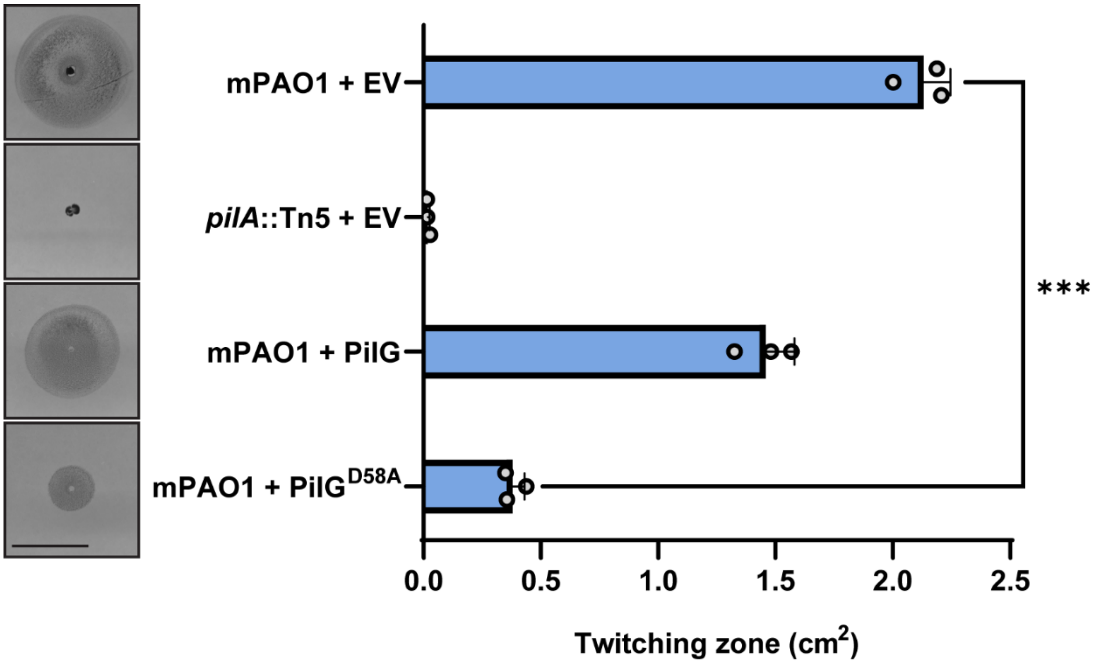



**Figure S1: Expressing $PilG^{D58A}$ suppresses *P. aeruginosa* twitching motility.** Quantification of sub-agar stab twitching motility zones of an mPAO1 expressing PilG. Representative crystal violet-stained twitching zones are shown to the left. Bars represent the means of duplicate samples from three independent experiments ± SD. Scale bar = 1cm. All strains were induced with 0.1% arabinose. *****: $p < 0.001$; (Two-tailed Welch’s *t*-test). **EV**: empty pHERD30T vector, **PilG** or **$PilG^{D58A}$**: indicated PilG variant in pHERD30T vector.

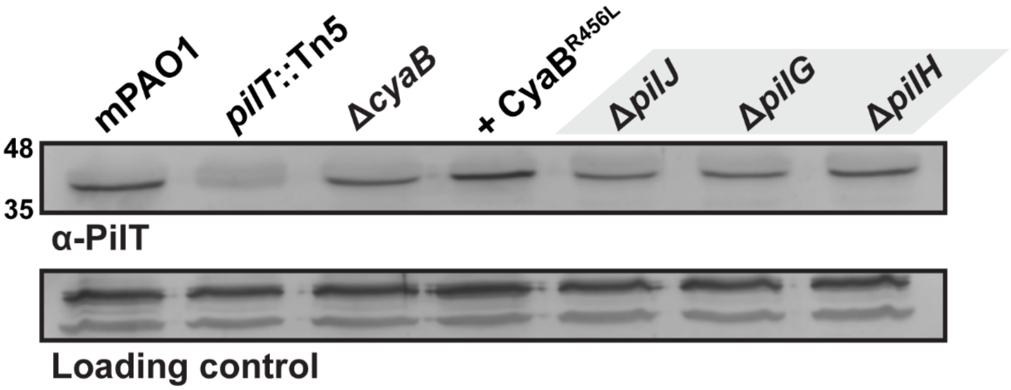


**Figure S2: PilT levels are unchanged at varying intracellular cAMP levels.** Representative PilT Western blot. Sample loading was normalized to a non-specific band shown below. Strains grouped in the grey box are all in a Δ*pilJ* background. Molecular weight is indicated to the left. Blot is representative of three independent experiments. **+CyaB**$^{\mathbf{R456L}}$: CyaB R456L in pBADGr vector expressed in mPAO1.

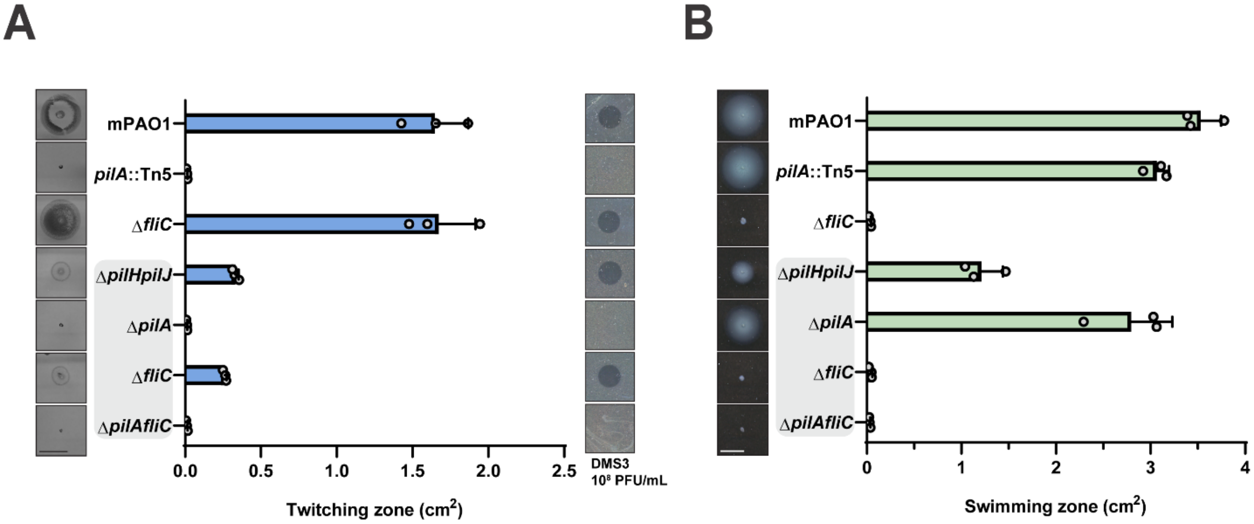


**Figure S3: The Δ*pilJpilH* mutants lacking major pilin or flagellin subunits do not phenotypically demonstrate function of either system. (A)** Quantification of sub-agar stab twitching motility zones of major pilin (*pilA*) or flagellin (*fliC*) subunit mutants. Representative crystal violet-stained twitching zones are shown to the left. Strains grouped in the grey box are all in a Δ*pilJpilH* background. Bars represent the means of triplicate samples from three independent experiments ± SD. Boxes to the right show representative DMS3 plaquing on a bacterial lawn of the same strain. **(B)** Quantification of swimming motility zones of of major pilin or flagellin subunit mutants. Representative swimming zones are shown to the left. Strains grouped in the grey box are all in a Δ*pilJpilH* background. Bars represent the means of duplicate samples from three independent experiments ± SD. All scale bars = 1 cm.

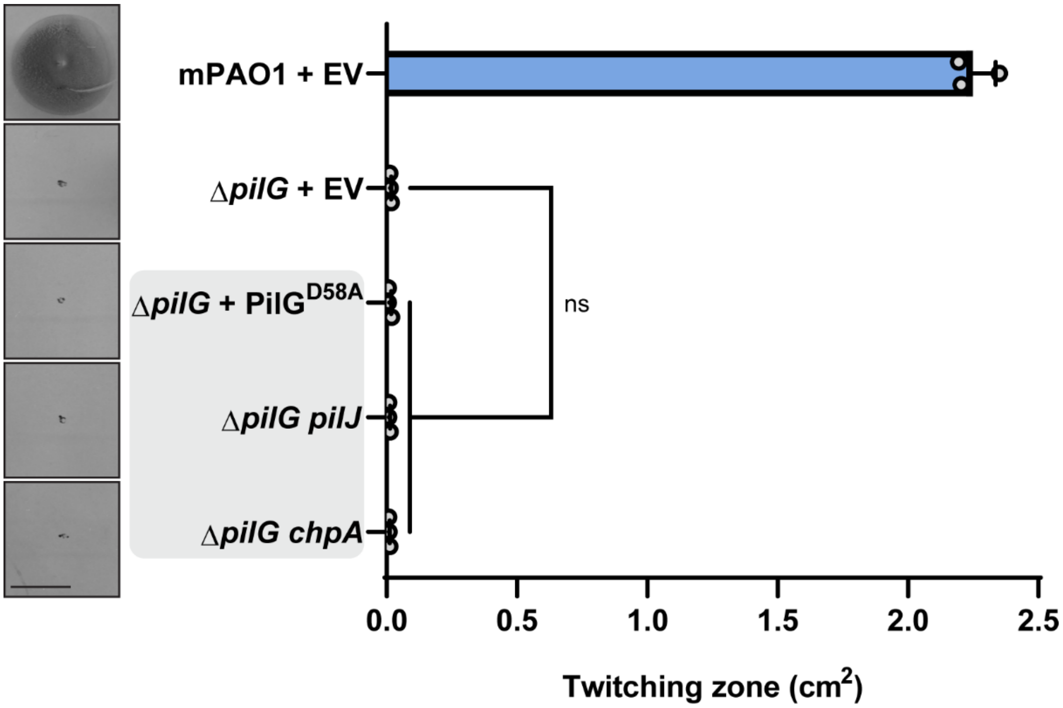


**Figure S4: Complementing PilG$^{D58A}$ does not rescue twitching motility.** Quantification of sub-agar stab twitching motility zones of *pilG* mutants expressing non-phosphorylatable PilG. Representative crystal violet-stained twitching zones are shown to the left. Strains grouped in the grey box are all expressing PilG$^{D58A}$ induced with 0.1% arabinose. Bars represent the means of triplicate samples from three independent experiments ± SD. Scale bar = 1 cm. **ns**: $p > 0.05$; (One-way ANOVA with Dunnett’s test for multiple comparisons). **EV**: empty pHERD30T vector, **PilG$^{D58A}$**: N-terminally V5-tagged PilG D58A in pHERD30T vector.

### Supplemental Tables

#### Table S1: All strains and plasmids used in this study.

| **Strains** | | |
| --- | --- | --- |
| **Strain name** | **Genotype** | **Source** |
| ***E. coli* strains** | | |
| DH5α | *F-φ80lacZΔM15* Δ(*lacZYA-argF*)*U169 recA1 endA1 hsdR17*(*rk−, mk+*) *phoA supE44 thi-1 gyrA96 relA1 λ−* | Invitrogen |
| SM10 | *thi-1 thr leu tonA lacY supE recA*::*RP4-2-Tc::Mu* (*KmR*) | Invitrogen |
| ***P. aeruginosa* strains** | | |
| mPAO1 | WT | (1) |
| *pilA*::Tn5 | mPAO1 *pilA* transposon mutant | (1) |
| Δ*pilG* | mPAO1 *pilG* deletion | This study |
| Δ*pilH* | mPAO1 *pilH* deletion | This study |
| Δ*pilGH* | mPAO1 *pilGH* deletion | This study |
| $PilG^{D58A}$ | mPAO1 $PilG^{D58A}$ chromosomal knock-in | This study |
| $PilH^{D52A}$ | mPAO1 $PilH^{D52A}$ chromosomal knock-in | This study |
| $PilGH^{D58A/D52A}$ | mPAO1 $PilG^{D58A}$ and $PilH^{D52A}$ chromosomal knock-ins | This study |
| Δ*pilJ* | mPAO1 *pilJ* deletion | This study |
| Δ*pilJ pilG* | mPAO1 *pilJ* and *pilG* deletions | This study |
| Δ*pilJ pilH* | mPAO1 *pilJ* and *pilH* deletions | This study |
| Δ*pilJ* $PilG^{D58A}$ | mPAO1 *pilJ* deletion and $PilG^{D58A}$ chromosomal knock-in | This study |
| Δ*pilJ* $PilH^{D52A}$ | mPAO1 *pilJ* deletion and $PilH^{D52A}$ chromosomal knock-in | This study |
| mPAO1 + pHERD30T | WT mPAO1 with empty pHERD30T | (2) |
| *pilA*::Tn5 + pHERD30T | mPAO1 *pilA* transposon mutant with empty pHERD30T | This study |
| Δ*pilJ* + pHERD30T | mPAO1 *pilJ* deletion with empty pHERD30T | This study |
| Δ*pilJ pilH* + pHERD30T | mPAO1 *pilJ* and *pilH* deletion background with empty pHERD30T | This study |
| Δ*pilJ pilH* + PilH-pHERD30T | mPAO1 *pilJ* and *pilH* deletion background with PilH in pHERD30T | This study |
| Δ*pilJ pilH* + PilH-pHERD30T | mPAO1 *pilJ* and *pilH* deletion background with $PilH^{D52A}$ in pHERD30T | This study |
| Δ*pilGH pilJ* + pHERD30T | mPAO1 *pilGH* and *pilJ* deletion with empty pHERD30T | This study |
| Δ*pilGH pilJ* + PilG-pHERD30T | mPAO1 *pilGH* and *pilJ* deletion with PilG in pHERD30T | This study |
| Δ*pilGH pilJ* + PilH-pHERD30T | mPAO1 *pilGH* and *pilJ* deletion with PilG in pHERD30T | This study |

| | | |
|---|---|---|
| Δ*pilGH pilJ* + PilG-pHERD30T | mPAO1 *pilGH* and *pilJ* deletion with PilG in pHERD30T | This study |
| Δ*pilGH pilJ* + $PilG^{D58A}$-pHERD30T | mPAO1 *pilGH* and *pilJ* deletion with $PilG^{D58A}$ in pHERD30T | This study |
| Δ*pilGH pilJ* + $PilH^{D52A}$-pHERD30T | mPAO1 *pilGH* and *pilJ* deletion with $PilH^{D52A}$ in pHERD30T | This study |
| mPAO1 + PilG-pHERD30T | WT mPAO1 with PilG in pHERD30T | This study |
| mPAO1 + $PilG^{D58A}$-pHERD30T | WT mPAO1 with $PilG^{D58A}$ in pHERD30T | This study |
| mPAO1 + cAMP reporter | mPAO1 with cAMP reporter plasmid | (3) |
| *pilA*::Tn5 + cAMP reporter | mPAO1 *pilA*::Tn5 with cAMP reporter plasmid | (3) |
| Δ*cyaB* + cAMP reporter | mPAO1 Δ*cyaB* with cAMP reporter plasmid | (3) |
| mPAO1 + cAMP reporter pBADGr-CyaB R456L | mPAO1 with cAMP reporter plasmid and CyaB R456L in pBADGr | (3) |
| Δ*pilJ* + cAMP reporter | mPAO1 Δ*pilJ* with cAMP reporter plasmid | This study |
| Δ*pilJ pilG* + cAMP reporter | mPAO1 Δ*pilJ pilG* with cAMP reporter plasmid | This study |
| Δ*pilJ pilH* + cAMP reporter | mPAO1 Δ*pilJ pilH* with cAMP reporter plasmid | This study |
| Δ*pilJ* $PilG^{D58A}$ + cAMP reporter | mPAO1 Δ*pilJ* $PilG^{D58A}$ with cAMP reporter plasmid | This study |
| Δ*pilJ* $PilH^{D52A}$ + cAMP reporter | mPAO1 Δ*pilJ* $PilH^{D52A}$ with cAMP reporter plasmid | This study |
| *pilO*::FRT | mPAO1 *pilO* FRT mutant | (4) |
| *pilT*::Tn5 | mPAO1 *pilT* transposon mutant | (1) |
| mPAO1 + pBADGr CyaB R456L | mPAO1 with CyaB R456L in pBADGr | (5) |
| Δ*fliC* + cAMP reporter | mPAO1 Δ*fliC* with cAMP reporter plasmid | This study |
| Δ*pilJ pilH pilA* + cAMP reporter | mPAO1 Δ*pilJ pilH pilA* with cAMP reporter plasmid | This study |
| Δ*pilJ pilH fliC* + cAMP reporter | mPAO1 Δ*pilJ pilH fliC* with cAMP reporter plasmid | This study |
| Δ*pilJ pilH pilA fliC* + cAMP reporter | mPAO1 Δ*pilJ pilH pilA fliC* with cAMP reporter plasmid | This study |
| Δ*fliC* | mPAO1 *xfliC* deletion | Burrows lab |
| Δ*xcpT* | mPAO1 *xcpT* deletion | Burrows lab |
| Δ*chpA* | mPAO1 *chpA* deletion | This study |
| Δ*chpA pilG* | mPAO1 *chpA* and *pilG* deletion | This study |
| Δ*chpA pilH* | mPAO1 *chpA* and *pilH* deletion | This study |
| Δ*chpA* $PilG^{D58A}$ | mPAO1 *chpA* deletion and $PilG^{D58A}$ chromosomal knock-in | This study |

| | | |
|---|---|---|
| Δ*chpA* $PilH^{D52A}$ | mPAO1 *chpA* deletion and $PilH^{D52A}$ chromosomal knock-in | This study |
| Δ*chpA* + cAMP reporter | mPAO1 Δ*chpA* with cAMP reporter plasmid | This study |
| Δ*chpA pilH* + cAMP reporter | mPAO1 Δ*chpA pilH* with cAMP reporter plasmid | This study |
| Δ*pilG* + pHERD30T | mPAO1 Δ*pilG* with empty pHERD30T | This study |
| Δ*pilG* + V5-PilG-pHERD30T | mPAO1 Δ*pilG* with N-terminally V5-tagged PilG in pHERD30T | This study |
| Δ*pilG pilJ* + pHERD30T | mPAO1 Δ*pilG pilJ* with empty pHERD30T | This study |
| Δ*pilG pilJ* + V5-PilG-pHERD30T | mPAO1 Δ*pilG pilJ* with N-terminally V5-tagged PilG in pHERD30T | This study |
| Δ*pilG chpA* + pHERD30T | mPAO1 Δ*pilG chpA* with empty pHERD30T | This study |
| Δ*pilG chpA* + V5-PilG-pHERD30T | mPAO1 Δ*pilG chpA* with N-terminally V5-tagged PilG in pHERD30T | This study |
| Δ*pilG* + V5-$PilG^{D58A}$-pHERD30T | mPAO1 Δ*pilG* with N-terminally V5-tagged $PilG^{D58A}$ in pHERD30T | This study |
| Δ*pilG pilJ* + V5-$PilG^{D58A}$-pHERD30T | mPAO1 Δ*pilG pilJ* with N-terminally V5-tagged $PilG^{D58A}$ in pHERD30T | This study |
| Δ*pilG chpA* + V5-$PilG^{D58A}$-pHERD30T | mPAO1 Δ*pilG chpA* with N-terminally V5-tagged $PilG^{D58A}$ in pHERD30T | This study |
| **Plasmid list** | | |
| **Plasmid name** | **Characteristics** | **Source** |
| pEX18Gm | Suicide vector for gene replacement | (6) |
| pEX18Gm-Δ*pilG* | *pilG* deletion construct | This study |
| pEX18Gm-Δ*pilH* | *pilH* deletion construct | This study |
| pEX18Gm-Δ*pilGH* | *pilGH* double deletion construct | This study |
| pEX18Gm-$PilG^{D58A}$ | $PilG^{D58A}$ knock-in construct | This study |
| pEX18Gm-$PilH^{D52A}$ | $PilH^{D52A}$ knock-in construct | This study |
| pEX18Gm-Δ*pilJ* | *pilJ* deletion construct | This study |
| pEX18Gm-Δ*chpA* | *chpA* deletion construct | This study |
| pEX18Gm-Δ*pilA* | *pilA* deletion construct | (7) |
| pEX18Gm-Δ*fliC* | *fliC* deletion construct | (7) |
| pHERD30T | Arabinose-inducible broad host range expression vector | (2) |
| PilG-pHERD30T | PilG in pHERD30T | This study |
| PilH-pHERD30T | PilH in pHERD30T | This study |
| $PilG^{D58A}$-pHERD30T | $PilG^{D58A}$ in pHERD30T | This study |

| | | |
|---|---|---|
| PilH$^{D52A}$-pHERD30T | PilH$^{D52A}$ in pHERD30T | This study |
| V5-PilG-pHERD30T | N-terminally V5-tagged PilG in pHERD30T | This study |
| V5-PilG$^{D58A}$-pHERD30T | N-terminally V5-tagged PilG$^{D58A}$ in pHERD30T | This study |
| cAMP reporter (*PaQa*:YFP/*rpoD*:mKate) | cAMP reporter plasmid | (8) |
| pBADGr-CyaB$^{R456L}$ | CyaB$^{R456L}$ expression construct in pBADGr | (5) |

#### Table S2: All primers used in this study.

| **Primers** | | |
|---|---|---|
| **Primer name** | **Characteristics** | **Sequence** |
| ΔPilG UpS_Fwd | For making delta PilG construct - Upstream region | ATATGAGCTCTCCGCTTCCAGTTCGAAC |
| ΔPilG UpS_Rev | For making delta PilG construct - Upstream region | ATATTCTAGAGAATCGTTTTCGAATCGTCG |
| ΔPilG DnS_Fwd | For making delta PilG construct - Downstream region | ATATTCTAGACAGCAAGGAAGAGCTGCTG |
| ΔPilG DnS_Rev | For making delta PilG construct - Downstream region | ATATAAGCTTTCTGAACGTCCGACATGC |
| ΔPilH UpS_Fwd | For making delta PilH construct - Upstream region | ATATGAGCTCACACAGAAGAATGATTCACCGAG |
| ΔPilH UpS_Rev | For making delta PilH construct - Upstream region | ATATTCTAGACATGGCGGTCAGCTTGTAC |
| ΔPilH DnS_Fwd | For making delta PilH construct - Downstream region | ATATTCTAGATGGACGAAGAGACCCTGC |
| ΔPilH DnS_Rev | For making delta PilH construct - Downstream region | ATATAAGCTTAGCTGTTCGCTGAAGGTGTC |
| PilG D58A_Fwd | For making a PilG D58A point mutant | AACATCATTTTCGTCGCCATCATGATGCCGCGCCTG |
| PilG D58A_Rev | For making a PilG D58A point mutant | CAGGCGCGGCATCATGATGGCGACGAAAATGATGTT |
| PilG D58A UpS_Fwd | For making a PilG D58A point mutant. PilG upstream region. Compatible with PilH D52A background | ATATTCTAGACGCTTCCAGTTCGAACCAG |
| PilG D58A DnS_Rev | For making a PilG D58A point mutant. PilG upstream region. Compatible with PilH D52A background | ATATAAGCTTCCGTTCTCGGCCTTGAGTAC |
| PilH D52A_Fwd | For making a PilH D52A point mutant | GACGTGGTCCTGATGGCCATCGTCATGCCCGGCCTC |
| PilH D52A_Rev | For making a PilH D52A point mutant | GAGGCCGGGCATGACGATGGCCATCAGGACCACGTC |
| PilH D52A UpS_Fwd | For making a PilH D52A point mutant. PilH upstream region. Compatible with PilG D58A background | ATATTCTAGAGCGCCCTGATCAAGAACAAC |

| | | |
|---|---|---|
| PilH D52A DnS_Rev | For making a PilH D52A point mutant. PilH upstream region. Compatible with PilG D58A background | ATATAAGCTTAACACGTCCAGGTGCTCCAC |
| ΔPilJ UpS_Fwd | For making delta PilJ construct - Upstream region | ATATGAATTCGTCGGCGAAGTCCTGCAC |
| ΔPilJ UpS_Rev | For making delta PilJ construct - Upstream region | ATATGGATCCAACAGCCCCGCGATCAC |
| ΔPilJ DnS_Fwd | For making delta PilJ construct - Downstream region | ATATGGATCCAAGATGGCGAGCGAGATGC |
| ΔPilJ DnS_Rev | For making delta PilJ construct - Downstream region | ATATAAGCTTGCACATCGCCAGCGAGTAG |
| ΔChpA UpS_Fwd | For making delta ChpA construct - Upstream region | ATATGAATTCCCTACTCGCTGGCGATGTG |
| ΔChpA UpS_Rev | For making delta ChpA construct - Upstream region | ATATTCTAGAGCCTGTTTCAGGGTTTCGG |
| ΔChpA DnS_Fwd | For making delta ChpA construct - Downstream region | ATATTCTAGACTCGGCAAGCCTTACCAGG |
| ΔChpA DnS_Rev | For making delta ChpA construct - Downstream region | ATATAAGCTTGTCGAGAAATGCCTTCACCG |
| PilG_Fwd | For cloning PilG into pHERD30T | ATATGAATTCTAGGGCGAACATGGAACAG |
| PilG_Rev | For cloning PilG into pHERD30T | ATATAAGCTTTTAGGAAACGGCGTCC |
| V5-PilG_Fwd | For cloning PilG with an N-terminal V5-tag into pHERD30T | ATATGAATTCTAGGGCGAACATGGGTAAGCCTATCCCTAACCCTCTCCTCGGTCTCGATTCTACGATGGAACAGCAATCCGACG |
| PilH_Fwd | For cloning PilH into pHERD30T | ATATGAATTCTGATGGGGATCCCATGGC |
| PilH_Rev | For cloning PilH into pHERD30T | ATATAAGCTTTTAGCCCGCCAGCACC |
| PilJ_Fwd | For cloning PilJ into pHERD30T | ATATGAATTCGGGGGCCAAATATGAAGAAAATC |
| PilJ_Rev | For cloning PilJ into pHERD30T | ATATAAGCTTTGCTCAGGCCTGCTCCA |
